# TRIM25 exerts broad antiviral activity through diverse, virus-specific modes of RNA recognition

**DOI:** 10.64898/2026.11.30.770107

**Authors:** Lucía Álvarez, Louisa Iselin, Vincenzo Ruscica, Quan Gu, David Robertson, Janosch Hennig, Alfredo Castello

**Affiliations:** Molecular Systems Biology Unit, European Molecular Biology Laboratory (EMBL) Heidelberg, 69117 Heidelberg, Germany; MRC-University of Glasgow Centre for Virus Research, 464 Bearsden Road, Glasgow G61 1QH, Scotland, United Kingdom; Chair of Biochemistry IV, Biophysical Chemistry, University of Bayreuth, 95447 Bayreuth, Germany

**Author notes:** These authors contributed equally: Lucía Álvarez, Louisa Iselin, Vincenzo Ruscica.

## Abstract

TRIM25 is an interferon stimulated gene with antiviral activity, whose E3 ubiquitin ligase activity is triggered by RNA binding. However, how TRIM25 recognises diverse viral RNAs and how this recognition contributes to virus restriction remain poorly understood. Here, we investigated the importance of RNA binding to TRIM25 antiviral activity and characterised its interactions with viral RNA across three positive-sense RNA viruses from distinct families: Semliki Forest virus (SFV, *Togaviridae*), Zika virus (ZIKV, *Flaviviridae*), and coxsackievirus B3 (CVB3, *Picornaviridae*). Complementing TRIM25 knockout cells with wild-type or functionally impaired variants showed that RNA binding is critical for antiviral restriction, generally contributing more than E3 ligase activity. To define the molecular basis of viral RNA recognition, we used iCLIP2 to define the binding map of TRIM25 on viral RNAs. TRIM25 interacts with multiple sites throughout the SFV genome, although these sites are poorly conserved in the closely related Sindbis virus (SINV). By contrast, TRIM25 primarily binds the 3′ untranslated region of the ZIKV genome but preferentially recognises the CVB3 negative-strand antigenome. Despite these differences, TRIM25 retains its intrinsic sequence and structural preferences across infections. Together, these findings establish RNA binding as a key determinant of TRIM25 antiviral activity and reveal how conserved RNA recognition properties support virus-specific patterns of antiviral engagement.

## INTRODUCTION

RNA is central to the RNA virus life cycle, functioning as both genome and mRNA. Viral and cellular RNA-binding proteins (RBPs) thus regulate infection at multiple stages, including translation, replication, and assembly^1–3^. Cellular RBPs can also have critical antiviral roles. For example, a subset known as pattern recognition receptors (PRRs) detects unusual RNA features termed pathogen-associated molecular patterns (PAMPs). These features are enriched in viral RNA (vRNA) but rare or absent in cellular transcripts; examples include 5′-triphosphate ends, unmethylated caps, double-stranded RNA (dsRNA), and biased dinucleotide composition^4^. Moreover, a recent study showed that type I interferon regulates a broad range of RBPs, forming a complex antiviral programme that involves multiple cellular pathways^5^. Beyond sensing, RBPs can bind vRNA directly to influence viral replication, transcription, translation, and packaging^6^. Although a few examples of antiviral RBPs with defined RNA recognition mechanisms have been described, including ZAP-mediated recognition of CpG-enriched viral RNAs^7^, how antiviral RBPs recognise vRNA at the molecular level and how this recognition drives their effector functions remain unclear.

TRIM25 is an antiviral RBP and a member of the tripartite motif (TRIM) family of E3 ubiquitin ligases. It was first identified as a cofactor in innate immune signalling^8^. Subsequent large-scale RBP screens showed that TRIM25 binds RNA in living cells and identified its putative RNA-binding domain^9–12^. Mechanistic studies then established that RNA binding promotes E3 ligase activation^13,14^. Indeed, biophysical, structural, and functional analyses revealed that RNA binding induces the conformational rearrangements required to activate TRIM25’s E3 ubiquitin ligase activity^3,12^. TRIM25 restricts viruses from a broad range of RNA virus families, including the negative-stranded *Orthomyxoviridae*^15–17^, *Paramyxoviridae*^18^, *Filoviridae*^19^, and *Rhabdoviridae*^20,21^ as well as the positive-stranded *Flaviviridae*^14,22^*, Togaviridae*^23,24^, *Coronaviridae*^25,26^, and *Picornaviridae*^27^. Although initially linked to RIG-I signalling^8^, TRIM25 has since been implicated in ZAP-mediated restriction^23,24,28^ and may also restrict infection directly by binding viral RNA^15^ or viral proteins^21^. More recently, TRIM25 was proposed to act as a general sensor of exogenous RNA, with enhanced RNA-binding activity in the acidic environment of endosomes^29^.

Despite substantial advances in understanding TRIM25 antiviral activity, how it engages viral genomes with diverse sequences and structures remains largely unknown. To systematically map TRIM25-RNA interactions, we recently applied iCLIP2 to SINV-infected cells^12^. This method combines *in situ* ultraviolet crosslinking of protein–RNA complexes with cell lysis, stringent immunoprecipitation, and cDNA library preparation^30^, enabling comprehensive maps of protein-binding sites on target RNAs at single-nucleotide resolution. By combining iCLIP2 with biophysical approaches, we found that TRIM25 specifically recognises purine-rich stem-loops through sequence- and structure-dependent interactions. These motifs are abundant in the SINV genome, and their recognition redistributes TRIM25 to viral replication organelles (vROs), where its antiviral activity occurs.

Important questions about TRIM25 antiviral activity remain unresolved: whether TRIM25 recognises viral RNAs beyond established model systems through a common mechanism, and whether its binding sites are conserved between closely related viruses. To address these questions, we analysed positive-strand RNA viruses from distinct families and found that TRIM25 restricted most of those tested. Systematic iCLIP2 profiling revealed markedly different, virus-specific patterns of viral RNA engagement, from broadly distributed or regionally concentrated binding on positive-strand genomes to selective recognition of negative-strand RNA. However, TRIM25 intrinsic sequence and structural preferences were preserved across viruses. Together, these findings extend our understanding of TRIM25-RNA interactions across diverse viral genomes and reveal substantial variation in viral RNA-binding patterns, which may reflect differences in viral RNA abundance, accessibility, and relative RNA-protein stoichiometry.

## RESULTS

### TRIM25 exhibits virus-specific antiviral activity

The recent finding that RNA binding is essential for TRIM25’s E3 ubiquitin ligase activity led us to examine how TRIM25 engages vRNA across representative positive-sense single-stranded (+ss)RNA viruses (Table 1). Semliki Forest virus (SFV; *Togaviridae*) was selected due to its close relationship with the Sindbis virus (SINV; *Togaviridae*), for which detailed binding data to its genome is available^12^. We then extended the analysis to additional families, including Zika virus (ZIKV; *Flaviviridae*), Cocksackievirus B3 (CVB3; *Picornaviridae*), and human coronavirus OC43 (HCoV-OC43; *Coronaviridae*). Together, these viruses span distinct genome organisations and infection strategies within the (+)ssRNA class. We first assessed the antiviral activity of TRIM25, as well as the relative importance of its RNA-binding and E3-ligase activities for these viruses, using HEK293 Flp-In TRIM25 knockout (KO) cell lines complemented with wild-type (WT) proteins, variants with partial (m3) or full (m9) RNA-binding-deficiency, or a catalytically inactive E3-ligase mutant (E3-dead)^12^. To monitor viral fitness, we used chimeric viruses expressing mCherry or GFP and measured infection kinetics in an atmospherically controlled plate reader (Figure 1). Key findings were validated by endpoint Western blotting (WB; SI Figure 1). TRIM25-WT suppressed all tested viruses except HCoV-OC43 (Figure 1a–c; Figure S1). Recent work showed that the SARS-CoV-2 nucleocapsid (N) protein promotes innate TRIM25 scape^31^ . Given the similarity between SARS-CoV-2 and HCoV-OC43, a comparable mechanism may operate in HCoV-OC43.

**Figure 1.**
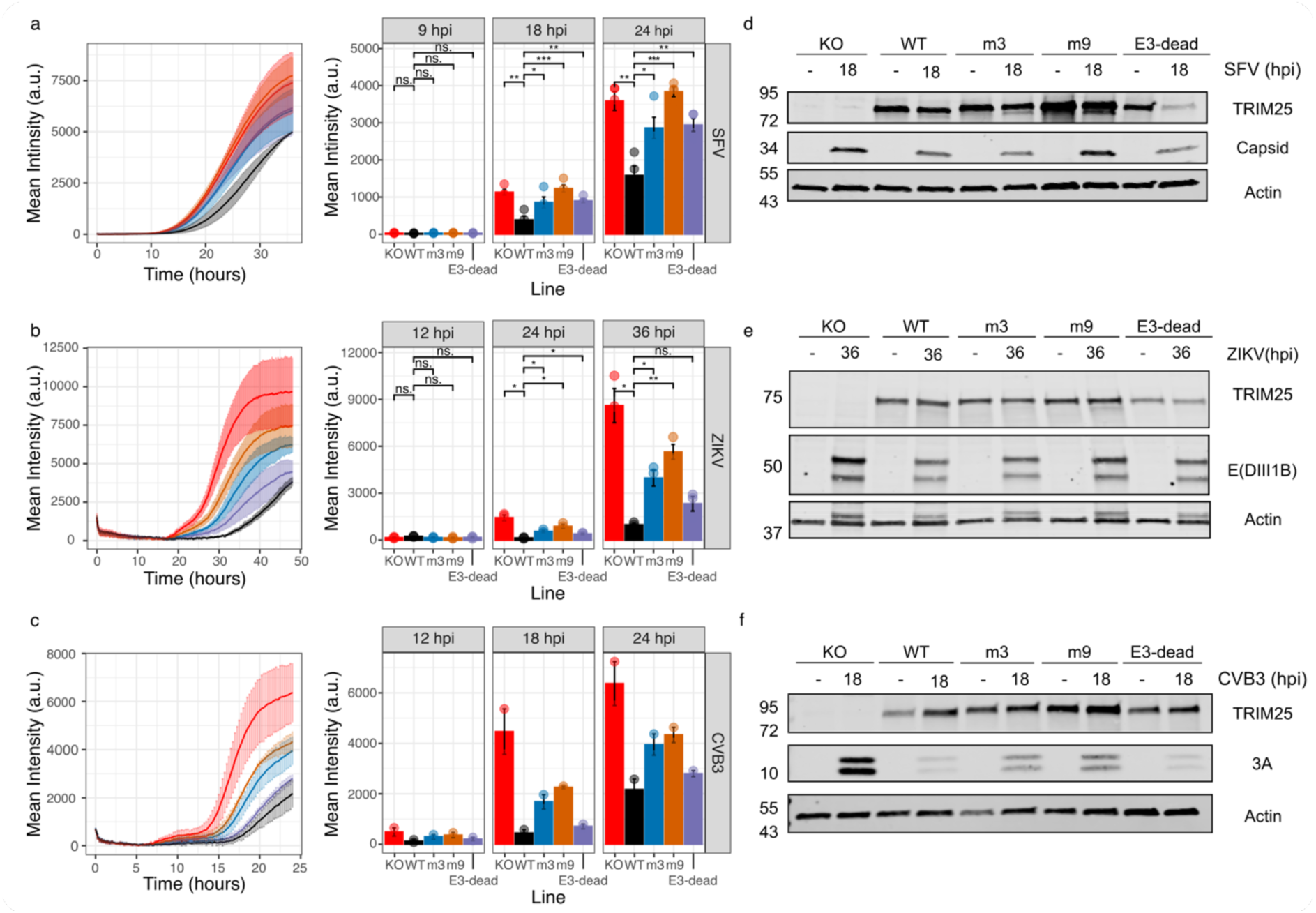
TRIM25 is essential for antiviral activity, and both its RNA-binding property and its E3-ligase function are required for the full effect. (a–c) Antiviral activity was assessed in TRIM25 knockout (KO; red), wild-type (WT; black) and mutant (m3; blue, m9; orange and E3-dead; purple) cell lines infected with mCherry-SFV **(a)**, GFP-ZIKV **(b)** or GFP-CVB3 **(c)**. Fluorescence intensity, indicating viral replication, was measured every 15 minutes using a plate reader with atmospheric control (5% CO₂, 37 °C). The curves represent the mean ± SD of six independent infections across three biological replicates. Statistical significance was determined by two-tailed homoscedastic t-tests (*p < 0.05; **p < 0.01; ***p < 0.001); no correction for multiple comparisons was applied. **(d–f)** Western blot analysis of lysates from the different TRIM25 KO, WT and mutant cell lines following infection with SFV **(d)**, ZIKV **(e)** or CVB3 **(f)**, showing TRIM25 expression and viral protein levels (MOI = 0.1). n = 3 for all experiments. Uncropped blots are provided in the source data.

TRIM25-dependent SFV restriction fully required RNA binding, as viral gene expression in cells expressing the RNA-binding-deficient m9 mutant was comparable to that in TRIM25-KO cells. Loss of RNA binding impaired restriction slightly more than loss of E3 ligase activity. This can be due to either an additional RNA-binding-dependent antiviral mechanism or a different penetrance of the null phenotype between the E3 ubiquitin ligase and RNA binding in these systems^12^. By contrast, the RNA-binding- and E3-ligase-deficient mutants retained a small but detectable antiviral activity against ZIKV and CVB3, although loss of RNA binding consistently caused greater effects than E3 ubiquitin ligase mutants. Consistent with RNA binding promoting TRIM25 E3 ligase activity^13,14^, these findings support overlapping RNA-binding- and E3-ligase-dependent restriction, alongside an additional antiviral contribution that depends on RNA binding but not E3 ligase activity. The relative contributions of these activities subtly differ among viruses, suggesting divergences in the restriction mechanism that warrant further investigation.

### TRIM25 binding shifts from 3′ UTRs to CDS of cellular mRNAs upon virus infection

Because RNA binding is critical for TRIM25 repression of SINV, SFV, ZIKV and CVB3, we sought to identify the viral RNA elements recognised by TRIM25. We therefore used iCLIP2 to map TRIM25-binding sites on viral RNA at single-nucleotide resolution during infection^12,30^. Principal component analysis showed that samples clustered by virus and that immunoprecipitate (IP) and size-matched input (SMI) controls separated clearly, supporting the quality of the datasets (Figure 2a).

**Figure 2.**
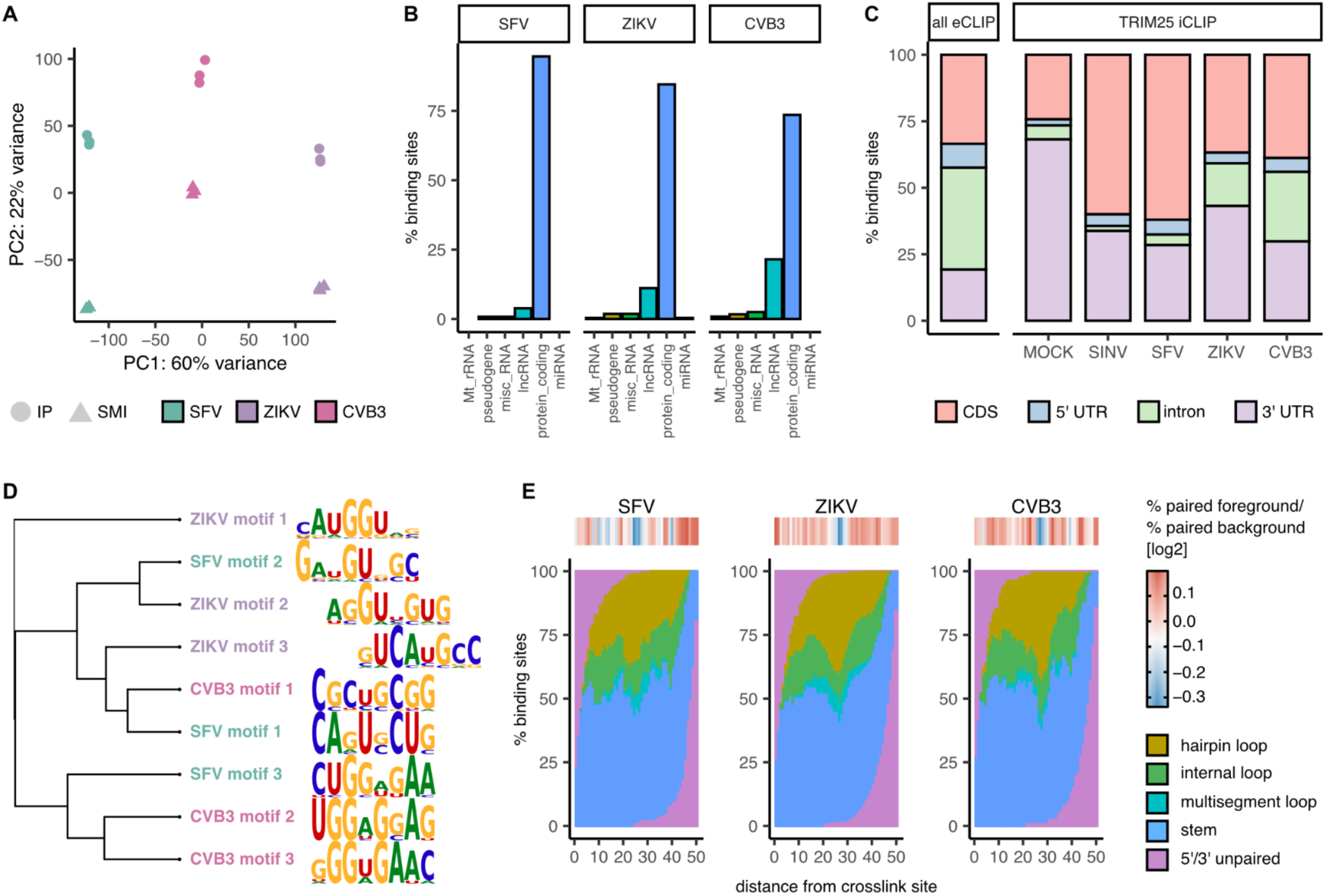
iCLIP2 analysis of TRIM25 exhibits conserved sequence and structural binding signatures with virus-dependent RNA target distribution. iCLIP2 was performed in HEK293 TRIM25 KO Flip-In cells expressing TRIM25-WT, infected with SFV, ZIKV, CVB3, or mock-infected. **(a)** Principal Component Analysis of iCLIP2 datasets shows clustering by infection condition. **(b)** Biotype classification of TRIM25-bound cellular RNAs. **(c)** Distribution of TRIM25 binding sites across 5′ UTRs, CDSs, and 3′ UTRs on cellular target RNAs for the different samples. For mock and SINV-infected samples, data were taken from Alvarez et al. (2024). **(d)** Enriched sequence motifs in infected samples cluster into two main groups: AGAA (motif 1) and UGG (motif 2). **(e)** The percentage of paired and unpaired sequences across the binding site for the infected samples. The dotted line indicates the peak in the crosslinking signal.

We first examined TRIM25 binding to cellular mRNAs and found that its distribution across gene features changed upon infection. In uninfected cells, TRIM25 associated predominantly with 3′ untranslated regions (UTRs). However, SFV infection shifted TRIM25 binding to coding sequences (CDSs), likely because virus-induced host translational shutoff reduces ribosome association with cellular mRNAs and increases CDS accessibility (Figure 2b–c). ZIKV and CVB3 infection also increased TRIM25 binding to CDSs, but the shift was smaller, likely reflecting lower sequencing depth for cellular mRNAs and possible differences in host translational shutoff kinetics (Figure 2b–c). These findings extend our earlier observations of TRIM25 binding shifting from 3′ UTRs to CDSs in SINV-infected cells ^12^, suggesting that this redistribution may be common to cytopathic infections associated with host translational shutoff.

Alternatively, altered RNA-binding preferences could explain TRIM25’s shift to CDSs. To test this possibility, we analysed sequence and structural features enriched at TRIM25-binding sites. However, TRIM25 retained its known preference for AG-rich and UGG motifs (Figure 2d) and step-loop structures (Figure 2e) during infection with all three viruses^12^. These findings indicate that TRIM25’s intrinsic sequence and structural preferences remain unchanged across infections and suggest increased CDS availability as the explanation for the binding shift.

### TRIM25 shows similar overall RNA-binding patterns but poorly conserved binding sites in closely related alphaviruses

Our multi-virus iCLIP2 datasets provide a valuable resource for defining the signatures TRIM25 recognises in viral RNA. We first examined the SFV dataset because its close similarity to SINV, for which TRIM25-binding data were already available. Multiple TRIM25 binding sites were significantly enriched on SFV RNA over controls, with these discrete peaks surpassing the background signal, which was most pronounced in the final third of the genome, corresponding to the subgenomic RNA region. The peaks are distributed across the whole genome, suggesting that TRIM25 engages with multiple regions of SFV RNA. This pattern is similar to that in the closely related SINV^12^ (Figure 3a).

**Figure 3.**
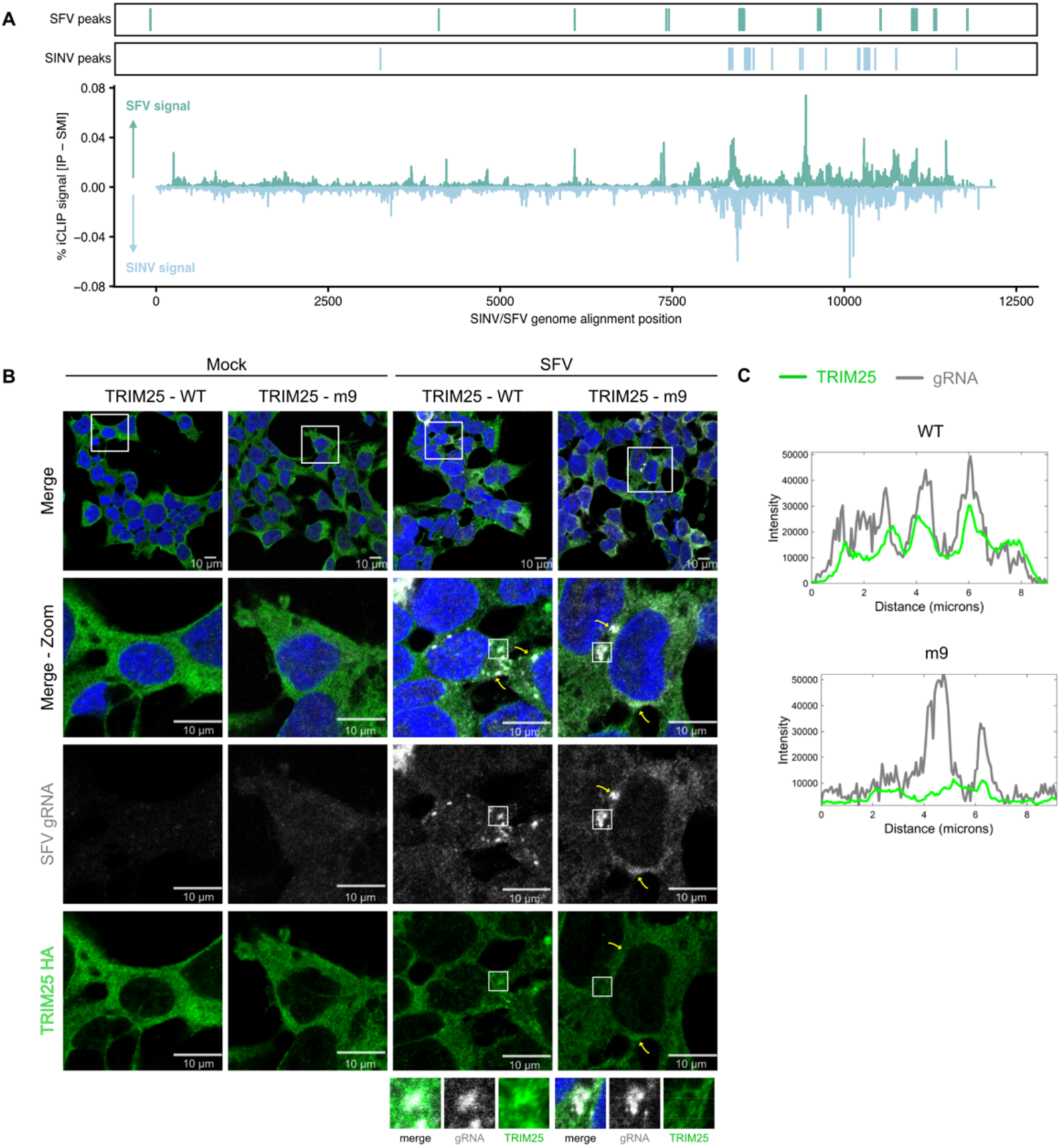
Comparative analysis of TRIM25 interaction with SINV and SFV genomes. **(a)** iCLIP2 binding profiles of TRIM25 WT or M9 on SFV (green) vs SINV (blue) RNAs aligned based on sequence homology between the two genomes. Signal peaks (>0.2% of SMI-normalised total signal) are indicated above the plot as green (SFV) and blue (SINV) bars. **(b)** Localization analysis by immunofluorescence and smFISH of TRIM25 (green) and SFV genomic RNA (gRNA, white) in mock and SFV infected cells. Nuclei are labelled with DAPI (blue). Insets highlight regions of colocalization. **(c)** Fluorescence intensity profiles of the regions of interest are displayed. TRIM25 (green) and SFV RNA (gray) in WT and m9 conditions.

This similarity in overall binding distribution prompted us to test whether TRIM25 binding sites are conserved between SINV and SFV. For this analysis, we mapped the binding profiles on both genomes after sequence alignment (Figure 3a). Interestingly, while both viruses showed a broad peak distribution, most peaks mapped to different positions, indicating that precise binding sites are poorly conserved between the two viruses. We next asked whether TRIM25 binding was associated with local RNA structural features by analysing predicted accessibility with RNAplfold. We first focused on high-confidence binding sites (logFC > 2, p < 0.01), which exhibited lower predicted accessibility than unbound regions in both viruses (Supplementary Figure S2b). This difference was significant for SINV (p = 0.026), but not SFV (p = 0.276), suggesting that the strongest TRIM25-binding sites in SINV tend to occur within locally structured RNA regions. We then examined the relationship between RNA accessibility and TRIM25 binding across the entire viral genome, considering all binding sites in 50 nt windows. This analysis revealed that TRIM25 signal correlates mildly but positively with predicted accessibility in both SINV (r_s_ = 0.183, p < 0.0001) and SFV (r_s_ = 0.090, p = 0.0121) (Supplementary Figure S2a). These observations suggest that, although the strongest SINV-binding sites tend to occur in less accessible regions, TRIM25 engagement across the viral genome is also influenced by RNA accessibility.

ZAP has been proposed as a key TRIM25 cofactor^24^ . Because ZAP targets CpG-rich regions and has been shown to target the alphavirus nsP open reading frame^32^, we examined whether TRIM25-binding peaks were enriched near CpG sequences. No such association was detected, suggesting that functional cooperation between the two proteins may not require nearby binding sites on the viral genome (Figure S2c).

To determine whether RNA binding affects TRIM25 localisation in SFV-infected cells, we combined single-molecule RNA fluorescence *in situ* hybridization (smFISH) with immunofluorescence (IF) to spatially localise the VROs and TRIM25, respectively. Both TRIM25-WT and the RNA-binding mutant TRIM25-m9 displayed a diffuse cytoplasmic distribution in uninfected cells. However, TRIM25-WT relocated to cytoplasmic foci that colocalize with gRNA and sgRNA signals, consistent with VROs (Figure 3e, f and SI Figure 2 d-e). Conversely, TRIM25-m9 remained diffusely distributed despite the presence of VROs, suggesting inefficient recruitment (Figure 3e,f and SI Figure 2d-e). These findings indicate that TRIM25 requires RNA-binding activity for recruitment to VROs, likely through interactions with locally concentrated viral RNA. This shared feature of SINV^12^ and SFV supports a model in which viral RNA recruits TRIM25 to VROs to enable its antiviral function, at least for alphaviruses.

### TRIM25 interacts with the ZIKV 3’UTR

To assess whether TRIM25 shows similar binding patterns on unrelated viral genomes, we analysed iCLIP2 data from cells infected with ZIKV, a representative member of the *Flaviviridae* family. TRIM25 binding was largely confined to the ZIKV 3′ UTR, a region common to genomic RNA and sfRNA, with little enrichment across the remaining genome (Figure 4a). The sfRNA is generated when XRN1-mediated degradation of genomic RNA stalls at a ring-like junction tertiary structure^33,34^. Although iCLIP2 cannot distinguish ZIKV genome from sfRNA, the complete lack of signal upstream of the 3′ UTR is consistent with binding to sfRNA, which lacks approximately the first three-quarters of the genomic sequence. The strongest signal mapped between the dumbbell (DB) and 3′ stem-loop (3′SL) structures (Figure 4b). Although this peak overlaps an AG dinucleotide, it does not lie within a predicted canonical stem-loop associated with TRIM25 binding. TRIM25 binding to the ZIKV genomic 3′ UTR is consistent with previous reports of its interaction with dengue virus (DENV) subgenomic flaviviral RNA (sfRNA)^22^.

**Figure 4.**
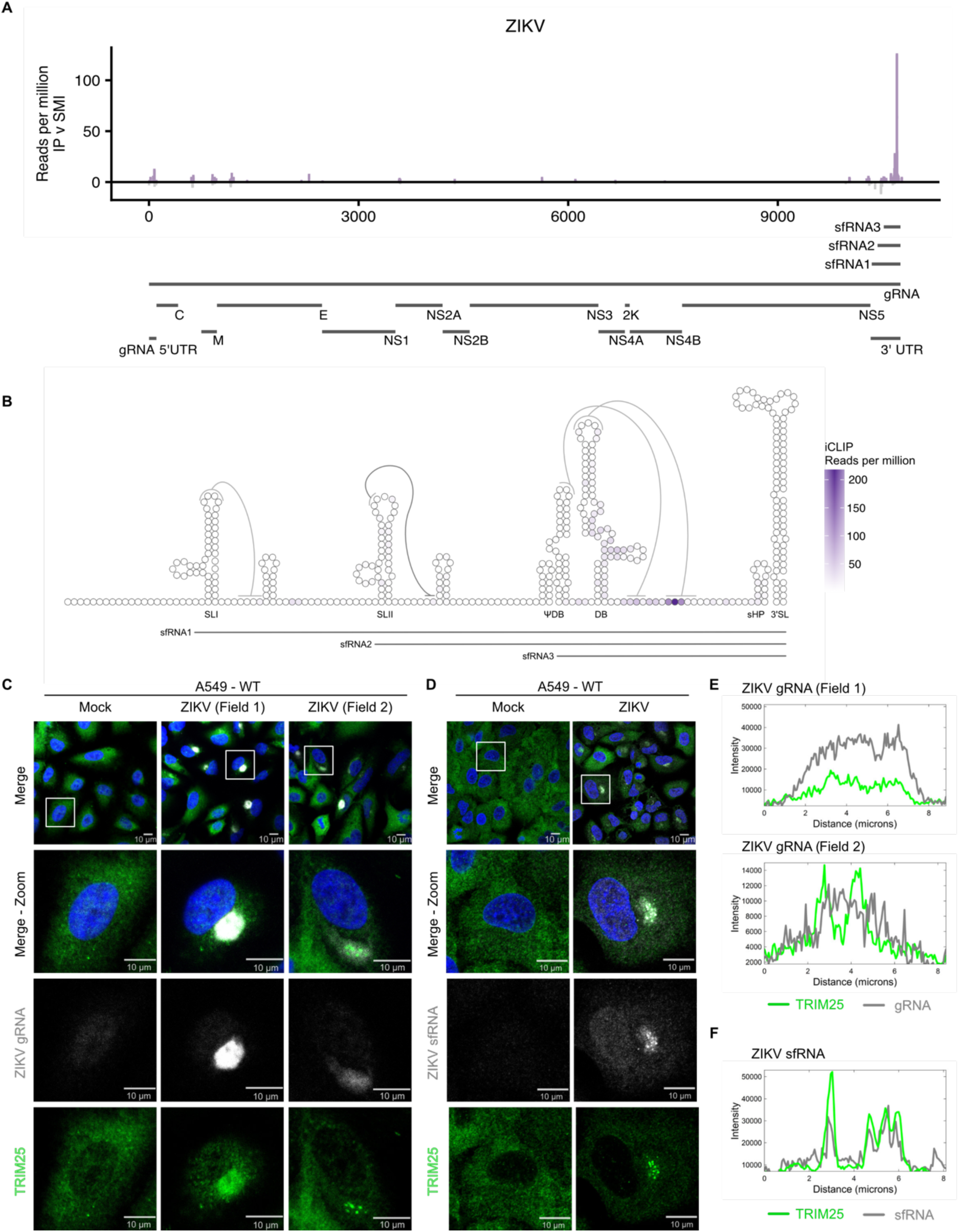
TRIM25 binding with ZIKV 3’UTR/subgenomic RNA . **(a)** Plot represent the difference in read counts (reads per million) between IP and SMI across genome positions. Significant TRIM25 binding sites (p < 0.01) are highlighted in purple.**(b)** Distribution of TRIM25 iCLIP2 signal across the ZIKV 3’UTR RNA structures. Signal intensity is mapped onto the predicted RNA secondary structure model adapted from Pallares et al (2020). **(c-d)** Localization analysis by immunofluorescence and smFISH of TRIM25 in A549 WT cells following ZIKV infection. TRIM25 (green), ZIKV genomic RNA (gRNA, white in b) and subgenomic (sfRNA, white in c) are visualized together with nuclei (DAPI, blue). **(e-f)** Fluorescence intensity profiles across representative regions from (c) and (d), respectively. TRIM25 (green) and ZIKV gRNA (gray, e) or sfRNA (gray, f).

We next tested whether local RNA accessibility could account for the pronounced TRIM25 enrichment in the ZIKV 3′ UTR. Unlike SINV and SFV, ZIKV showed no detectable genome-wide correlation between TRIM25 iCLIP2 signal and predicted accessibility (SI Figure S3a). High-confidence TRIM25-bound regions also tended to be less accessible than unbound regions, although the limited number of binding sites prevented robust conclusions; (SI Figure S3b), providing no evidence for a general preference for highly structured regions. Thus, while these analyses did not identify a clear relationship between predicted accessibility and TRIM25 binding, they suggest that TRIM25 could recognise specific RNA structural features within the ZIKV 3′ UTR.

To determine whether ZIKV infection alters TRIM25 cellular localisation in a similar manner to alphaviruses, we performed smFISH/IF analysis of ZIKV-infected A549 cells. Probing total ZIKV RNA revealed two distinct TRIM25 localization patterns. In a subset of infected cells, TRIM25 accumulated in large cytoplasmic ZIKV structures enriched in vRNA, consistent with the morphology of ZIKV VROs^35^ (Figure 4c,e). In other cells, TRIM25 colocalizes with punctate cytoplasmic structures that overlap with ZIKV RNA signal (Figure 4c,e). These observations reveal two patterns of TRIM25 localisation: large viral RNA-rich structures consistent with VROs and smaller cytoplasmic ZIKV RNA-positive puncta. This variation may reflect differences in VRO maturation or infection kinetics among individual cells. We further examined TRIM25 localisation using probes targeting the sfRNA-encoding region of the ZIKV 3′ UTR and observed colocalisation with TRIM25 in distinct cytoplasmic foci (Figure 4d,f). Together, these observations show that TRIM25 accumulates in ZIKV RNA-positive cytoplasmic structures of varying sizes and is associated with foci containing viral 3′ UTR sequences. These results are compatible with a possible interaction of TRIM25 with ZIKV sfRNA.

### TRIM25 interacts with CVB3 antigenome

The CVB3 infection dataset provides an additional positive-sense single-stranded RNA virus model for examining TRIM25 binding in infected cells. Unlike the other viruses tested, CVB3 showed no detectable TRIM25-binding sites on the positive-strand RNA genome (+RNA). Instead, TRIM25 signal was consistently enriched on negative-strand RNA antigenome (−RNA) (Figure 5a), a pattern unique to CVB3 among all the viruses analysed (Figure S4). In contrast to the focused ZIKV profile, multiple high-coverage peaks were distributed across the CVB3 antigenome, suggesting broad motif recognition without a regional binding bias (Figure 5b). Whether greater accessibility and reduced structural occlusion of the antigenome facilitate TRIM25 binding remains to be determined.

**Figure 5.**
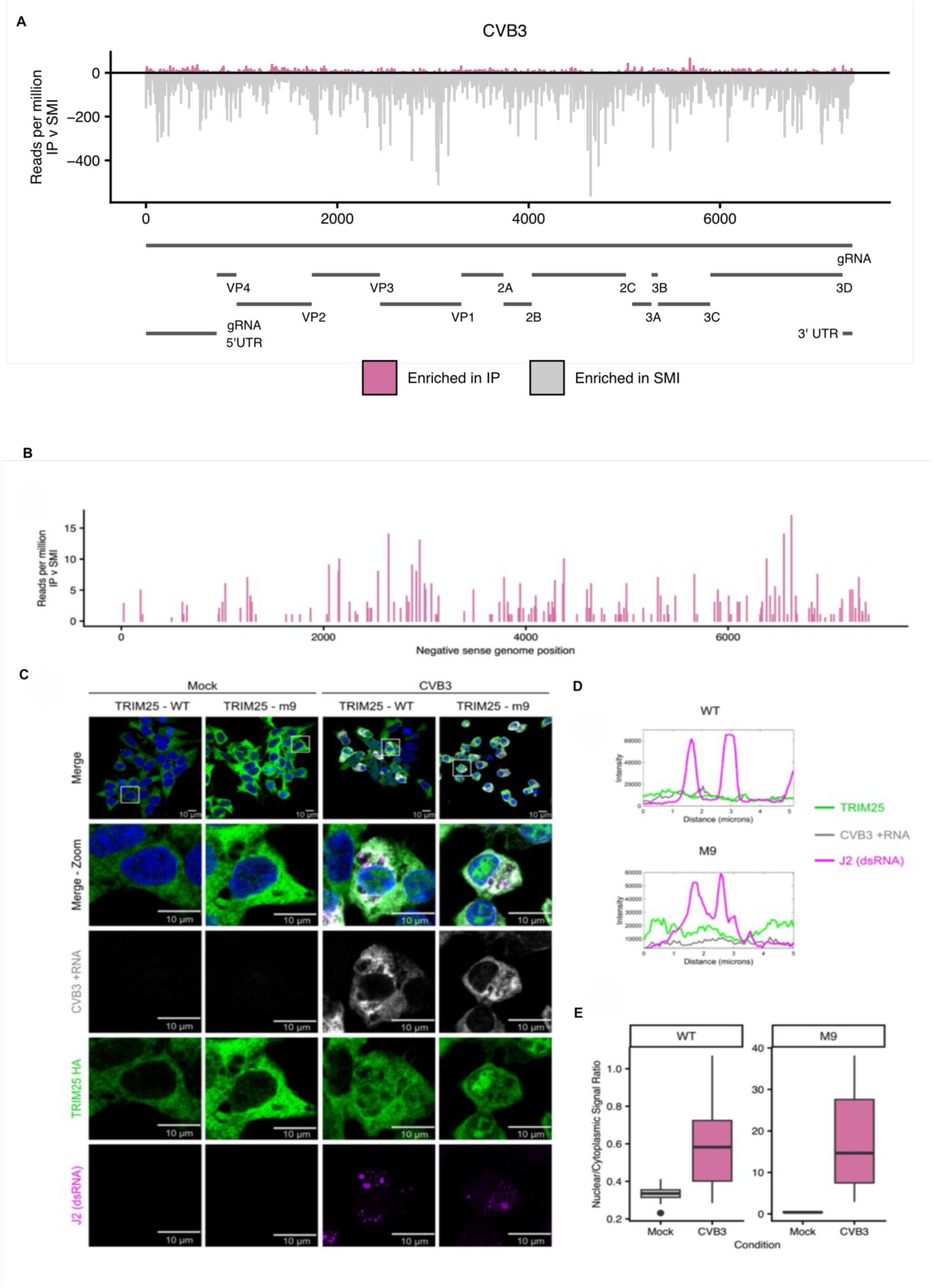
**(a)** Plot represent the difference in read counts (reads per million) between IP and SMI across genome positions. Significant TRIM25 binding sites (p < 0.01) are highlighted in pink **(b)** iCLIP2 profiling of TRIM25 binding on the negative strand of the CVB3 genome. **(c)** Localization analysis by immunofluorescence and smFISH in mock or CVB3-infected cells expressing TRIM25 WT or m9 (green). CVB3 +RNA is shown in white and dsRNA (magenta). Nuclei are labelled with DAPI (blue). **(d)** Fluorescence intensity profiles across representative regions of TRIM25 (green) CVB3 +RNA (white) and dsRNA (magenta). **(e)** Quantification of nuclear-to-cytoplasmic TRIM25 signal ratio in mock and CVB3-infected cells expressing WT- and m9-TRIM25.

The CVB3 antigenome is several orders of magnitude less abundant than the genome and accumulates in endoplasmic reticulum-derived vesicular compartments where viral replication occurs. We therefore asked whether preferential antigenome binding recruits TRIM25 to VROS. We combined immunofluorescence staining for TRIM25 and dsRNA, a marker of replication organelles, with smFISH detection of CVB3 +RNA (Figure 5c).

TRIM25 was present in CVB3 VROs, identified by strong +RNA signals, but showed no detectable accumulation (Figure 5c–d). The low abundance of the CVB3 −RNA antigenome relative to +RNA may limit TRIM25 retention in VROs, in contrast to viruses in which TRIM25 binds the positive strand. CVB3 infection, however, caused an increase of TRIM25 in the nucleus, potentially reflecting disrupted nucleocytoplasmic transport following Nup98 cleavage by the enteroviral 2A protease^36^. This redistribution occurred in both TRIM25-WT and TRIM25-m9 cells, indicating that it is independent of RNA binding (Figure 5e). The greater nuclear accumulation of TRIM25-m9 may reflect higher CVB3 infection levels resulting from its defective antiviral activity. TRIM25 nuclear accumulation is also consistent with the increased intronic binding detected by iCLIP2 (Figure 2c). Overall, these findings revealed that TRIM25 binds the low-abundance CVB3 negative strand, which does not cause extensive accumulation in VROs, opposite to what was observed with SINV, SFV and ZIKV.

## DISCUSSION

TRIM25 is an interferon-stimulated E3 ubiquitin ligase that restricts a broad range of viruses. It is also an RBP that recognises RNA by cooperative binding of the coiled-coil and PRY/SPRY domains, promoting a more compact conformation^12^. Indeed, binding to RNA triggers TRIM25 autoubiquitination and ubiquitination of ZAP in vitro and in cellular extracts, and these ubiquitination events are inhibited in presence of RNAses^13^. These findings support a regulatory role for RNA through RNA-induced conformational changes and scaffolding of the ligase with its substrates. TRIM25 preferentially recognises stem–loop structures with enriched AGAA and UGG motifs, particularly in the loop region. These motifs are preferences rather than a strict recognition code: their presence alone does not determine binding, which also depends on the surrounding RNA structure^12^. TRIM25 was found to bind SINV genome at multiple positions containing such step-loop structures, and binding induces accumulation of TRIM25 at VROs^12^. These findings raise the question of whether the links between TRIM25 RNA recognition, antiviral activity and localisation also hold for viruses other than SINV.

Here, we examined the contributions of TRIM25 RNA binding and E3 ubiquitin ligase activity to restriction of three positive-strand RNA viruses from distinct families: SFV, ZIKV and CVB3. TRIM25 potently restricted all three viruses, with RNA binding crucial in each model despite subtle virus-specific differences. E3 ubiquitin ligase activity also contributed to restriction, but disrupting it had lesser impact in ZIKV and CVB3 infection than RNA binding. These results suggest that RNA binding is as important as, and in some contexts more important than, E3 ubiquitin ligase activity for TRIM25’s antiviral function. Since RNA binding is required for ligase activation, we speculate that TRIM25 may also have an antiviral function independent of its ligase activity that warrants further investigation.

We also compared TRIM25 binding sites on viral RNA in cells infected with all these viruses. SINV and SFV share a similar overall binding pattern, with many individual binding sites across the viral genome. However, most of these sites are virus-specific and lack conservation in sequence or secondary structure across these two viruses despite their phylogenetic similarities. The identified sites, while virus-specific, were broadly compatible with TRIM25 sequence and structural preferences. This suggests that even if viral genomes vary in sequence, the properties by which TRIM25 recognise binding sites in the viral RNA are conserved. Analysis of predicted RNA accessibility further suggested that highly enriched SINV-binding sites tend to occur in locally structured regions, whereas weaker genome-wide associations with accessibility point to a more complex relationship between RNA structure and TRIM25 engagement. Importantly, the observed differences in binding profiles may also be influenced by viral RNA abundance, accessibility and the relative stoichiometry of TRIM25 and its RNA targets. In particular, the accumulation of alphavirus subgenomic RNA may contribute to the pronounced iCLIP2 signal in the final third of the SINV and SFV genomes. Thus, differences in iCLIP2 signal distribution do not necessarily imply changes in TRIM25’s intrinsic RNA-binding specificity.

In contrast to the broadly distributed binding observed in alphaviruses, TRIM25 iCLIP2 signal concentrated strongly in the 3′ UTR of ZIKV genome, a region shared by genomic RNA and sfRNA. This observation is particularly interesting given previous work showing that DENV sfRNA binds TRIM25 and interferes with its role in innate immune signalling^22^. However, our iCLIP2 data cannot distinguish TRIM25 binding to sfRNA from binding to the corresponding region of genomic RNA. Moreover, accumulation of sfRNA could contribute to the elevated crosslinking signal in this region without necessarily indicating preferential recognition of sfRNA over genome. Notably, TRIM25 still restricted ZIKV infection, indicating that the interaction between TRIM25 and sfRNA does not necessarily result in full inhibition of its antiviral activity. Whether TRIM25 engages genomic RNA, sfRNA or both during ZIKV infection, and how these interactions influence its antiviral function, remain important questions for future investigation.

TRIM25 engages multiple sites across alphavirus genomes and concentrates its ZIKV binding signal in the region shared by genomic RNA and sfRNA. However, it exhibits a completely different binding pattern in CVB3. In contrast to the other viruses, we did not observe binding to the positive-strand genome, but to multiple positions of the negative-strand or antigenome. Antigenomes are very low abundant compared with +RNA in picornavirus infected cells, and it is mainly involved in replication acting as a template for the synthesis of the genome. We thus hypothesise that TRIM25 might interfere directly with replication in CVB3 infection.

These virus-specific patterns of RNA engagement raise the question of how TRIM25 binding is coupled to the activity of its antiviral partners. ZAP is critical for TRIM25-mediated alphavirus restriction^23,24^, but how the two proteins cooperate remains unclear. TRIM25 may recruit or tether ZAP on viral RNA to inhibit translation. However, TRIM25 binding peaks in SFV and SINV show no clear association with CpG-rich regions or enrichment in the nsP region proposed as ZAP’s primary target^32^. If the cooperative function of these proteins require close proximity, it might be achieved via RNA folding bridging distant binding sites together. ZAP is also a potential target for TRIM25 mediated ubiquitination, although mutation of its reported ubiquitination sites does not impair antiviral activity^25^. Therefore, the exact mechanism by which TRIM25 regulates ZAP and other antiviral proteins warrants further investigation.

Previous work showed that TRIM25 is relocated to viral VROs in SINV-infected cells^12,37^ . We speculate that such relocation is triggered by the high concentration of viral RNA, which tethers TRIM25 through its RNA-binding activity. Such phenomenon is clearly observed also in the close related SFV, and the flavivirus ZIKV. We could observe to types of TRIM25-rich structures in ZIKV-infected cells, large cytoplasmic foci compatible with mature VROS, and small puncta that are compatible with either early factories or antiviral stress granules^38^, P-bodies or RNase L-induced bodies^39^. The identity of these small puncta while reflect two different scenarios: differences in infection kinetics across infected cells, or in individual cell’s ability to mount an effective antiviral response. Either way, the high concentration of viral RNA in small and large foci is the likely cause for the accumulation of TRIM25 as RNA-binding mutants fail to redistribute to these sites. Supporting this idea, we observed no TRIM25 accumulation at CVB3 VROs. TRIM25 primarily binds the scarce negative-strand antigenome, whose low abundance is unlikely to support extensive recruitment of TRIM25 to these sites. Whether this interaction directly impairs viral replication requires further investigation.

Together, our findings establish RNA binding as a key determinant of TRIM25’s broad antiviral activity and reveal virus-specific patterns of RNA recognition and subcellular localisation. TRIM25 binds widely across alphavirus genomes, concentrates its binding in the ZIKV 3′ UTR, and targets the CVB3 antigenome. Despite these differences, viral RNA recognition generally reflects shared preferences for stem–loop structures enriched in AGAA and UGG motifs, particularly in the loop region. RNA-dependent recruitment to replication organelles may facilitate cooperation with antiviral partners or modification of locally concentrated proteins. These findings link TRIM25’s shared biochemical properties to diverse infection contexts, providing a framework for defining the mechanisms underlying its antiviral versatility.

## MATERIALS AND METHODS

### Viruses

Semliki Forest virus (SFV) was generated inserting the tag mCherry at the 3’-end of SFV genome, downstream of a duplicated SINV subgenomic promoter^37^. Coxsackie B3 virus (CVB3) expressing eGFP (eGFP-CVB3) was cloned by inserting the eGFP coding sequence downstream of the viral 5’-UTR followed by a 3Cpro cleavage site^40^. ZIKV-WT MR766 (ATCC VR-84 strain)^41^. ZIKV-mCherry is described in Mutso et al., 2017^42^ and it is a gift from Andres Merits lab. HCoV-OC43 strain MA-P9 (ATCC VR-1558) is a gift from Sam Wilson lab.

### Western blotting

Samples were prepared by mixing with NuPAGE LDS Sample Buffer 4X (Thermo Fisher Scientific, #NP0008) and incubated at 95°C for 5 minutes. Proteins were resolved by SDS-PAGE for 50 min at 180 V and transferred to nitrocellulose membranes using the Trans-Blot Turbo Transfer System (Bio-Rad). Membranes were blocked for 1 hour at RT or overnight at 4◦C. 5% skimmed milk in 0.1% PBS-T was used for blocking and for the preparation of antibody dilutions. Membranes were incubated with primary antibodies either for 1 hour at RT or overnight at 4◦C. After three washes in 0.1% PBS-T, the membranes were incubated with the appropriate secondary antibodies for 1 hour at RT. The membranes were then washed three more times in 0.1% PBS-T prior to imaging. LI-COR Odyssey CLx imaging system for visualisation and Image Studio software for quantification.

### Fluorescence-based viral fitness assay

6x10^4^ cells were seeded in each well of a 96-well microplate with flat µClear bottom (Greiner Bio-One, #655986) in DMEM lacking phenol-red (Gibco # 31053028) and supplemented with 2% FBS and 1 mM sodium pyruvate. The different cell lines (KO rescued WT, E3-ligase dead, m3, and m9) were infected with CVB3-GFP, SFV-mCherry or Zika-GFP at 0.1 MOI in complete DMEM lacking phenol-red and supplemented with FBS 2%. Cells were incubated at 37°C and 5% CO_2_ in a CLARIOstar fluorescence plate reader (BMG Labtech) for 48 h in FBS 2%; mCherry or GFP signal was monitored by measuring fluorescence (mCherry: excitation 570 nm, emission 620 nm; eGFP: excitation 470 nm, emission 515 nm) every 15 minutes. Statistical significance of the difference in mCherry or mScarlet expression at 18 and 22 hpi was determined by t test (from n > 3).

### iCLIP2

To identify the TRIM25 binding sites for RNA for the WT protein on infected cells at a high resolution, we employed iCLIP2-seq as previously described^12,43^. Briefly, 10x10^6^ HEK293 TRIM25 cells were seeded in 10 cm dishes and incubated for 24 h. Cells were infected with MOI of 3 with SFV, CVB3 or ZIKV and harvested at 9 hpi and 18hpi respectively. Following a wash with PBS 1x, cells were UV irradiated with 300 mJ/cm2 at 254 nm before lysis and FLAG-based immunoprecipitation. To decide the number of cycles, a qPCR was performed using EvaGreen (Biotium, #31000), 2X Phusion HF PCRMaster mix and P5/P3 Solexa primers. The number of cycles used for each replicate can be found in the supporting information (Supplementary Table 1). The final PCR products were purified by using ProNex beads (Promega, # NG2001) which allow for selecting theDNA of the correct size. Each group of samples was pooled equimolarly and then mixed considering the number of samples of the IP and the SMI and the ratio of reads. The final library was processed using single-end sequencing mode with a NextSeq 500/550 High Output v2 kit (75 cycles, Illumina) as previously described^12^.

### Data processing for iCLIP2 and statistical analysis

Raw FASTQ files were demultiplexed using the Je Suite^44^ and adapters were trimmed using Cutadapt^45^. STAR was used to align reads to a concatenated human (GRCh38, ENSEMBL Release 106) and viral genomes in end-to-end alignment mode^46^. Only uniquely aligned reads were retained for downstream analysis. PCR duplicates were collapsed using unique molecular identifiers (UMIs) with the Je Suite. The crosslink truncation site for each read (-1 from the 5’ start site of the read) was extracted using BEDTools^47^. Peak calling was performed with HTSeq-clip and the R/Bioconductor package, DEW-seq^48^. HTSeq-clip was used to generate a sliding window annotation of the human and viral genomes (50nt window, 20nt step size) and calculate the frequency of crosslink truncation sites within each window. DEW-Seq was then used to calculate the differential enrichment of each window relative to size matched input control samples, with a cut-off of 2 log2 fold change and 0.01 adjusted p-value. Multiple hypothesis correction was performed using the Independent Hypothesis Weighting (IHW) method^49^. Overlapping windows were merged to form binding regions.

PCA was performed using DESeq2. Following size correction and variance stabilisation, the 1000 most variable sliding windows were selected and used for PCA plotting. Binding site properties, including gene name, biotype, gene feature, were extracted from the ENSEMBL genome annotation using the GenomicRanges R package^50^. Metagene analyses were performed using functions from the cliProfiler R package. Sequences for motif prediction and secondary structure prediction were defined for each binding site as a 50-nucleotide region, centred on the peak in BigWig signal. They were extracted from the CDS sequence of the longest isoform of the gene in which the binding site occurred. For motif prediction, a gene and gene region-matched background sequence was extracted for each binding site to allow for differential enrichment analysis. Enrichment analysis was performed using STREME from the MEME suite^51^. MotifStack was used to cluster and plot motifs^52^. Secondary structures were predicted using RNAfold from ViennaRNA^53^ and specific structure features were extracted by forgi^54^. Enrichment for paired sequence was calculated relative to 10 scrambled controls of each input sequence. Viral genome coverage in reads per million was calculated using BEDTools. Mean SMI signal was subtracted from mean IP signal for plotting. For direct comparison of iCLIP signal distributions between SINV and SFV genomes, percent IP signal at each genome position, with percent SMI signal subtracted, was calculated for both datasets. Signal distributions were plotted in shared coordinate space derived from the alignment of the SINV and SFV genomes using the msa package in R^55^.

### smFISH and Immunofluorescence assays

smFISH experiments were performed as previously described ^12^ with the following modifications. Briefly, 1.8 × 10^5^ HEK293 and 4×10^4^ cells were seeded on High Precision Coverslips (Marienfeld, #0117520) in DMEM with 10% FBS for 24 h at 37 °C. Cells were either mock-infected or virus-infected (SFV 3 MOI, ZIKA 5 MOI, CVB3 3 MOI) in serum-free DMEM for 1 h at 37 °C and media was subsequently replaced with 5% FBS-supplemented DMEM. At the indicated time post-infection, cells were washed twice with PBS and fixed in 4% formaldehyde for 15 min at room temperature. Cells were washed thrice for 5 min each with PBS. Cell permeabilization was performed with PBS supplemented with 0.2% Triton X-100 for 10 min at room temperature. Cells were washed twice with PBS for 5 min each, twice with 2x SSC for 5 min each, and twice with pre-hybridization buffer (pre-warmed, 2x SSC, and 10% deionized formamide in DEPC-treated water) for 20 min each at 37 °C. Cells were then incubated with 125 nM the corresponding virus-specific probes (Supplementary Table 2) in hybridization buffer (pre-warmed, 2x SSC, 10% deionized formamide, and 10% dextran sulphate in DEPC-treated water) at 37 °C overnight in a humidified chamber. From this point, cells were always maintained in the dark. Cells were washed twice with pre-warmed pre-hybridization buffer for 20 min at 37 °C, followed by two washes with 2X SSC for 5 min each.

From here on we perform Immunofluorescence. Cells were washed twice with 1X PBS 5 min each and were incubated with 1X PBS-Tween20-0.3% (PBS-T) supplemented with BSA 5% for 30 min followed by incubation primary antibodies in same buffer for 1 h. Next, the cells were washed thrice with PBS-T for 5 min each and incubated with secondary antibody in PBS-T supplemented with 5% BSA for 1 h. The cells were washed thrice in PBS-T and once in 1X PBS. Nuclear staining was performed with DAPI (1:1000 of 1 mg/mL stock) in 1X PBS for 10 min at room temperature, followed by two washes with 1x PBS for 5 min and one wash with DEPC-treated pure water for 1 min. Coverslips were mounted on glass slides using ProLong™ Diamond antifade mountant (ThermoFisher Scientific) and were imaged on a Zeiss LSM880 confocal system using a 63X oil objective (Plan-Apochromat 63x/1.4 Oil DIC M27). Acquired images were analyzed using Zeiss Zen 3.4 Blue Edition and FIJI software.

## Acknowledgements

The authors gratefully acknowledge support from the European Molecular Biology Laboratory. L.A. was supported by a fellowship from the EMBL Interdisciplinary (EI4POD) program under Marie Skłodowska-Curie Actions COFUND (847543) and acknowledges support by the Joachim Herz Foundation through an Add-on Fellowship for Interdisciplinary Life Sciences. L.I. is funded by BBSRC DTP scholarship number BB/M011224/1 V.R. is funded by the European Union’s Horizon 2020 research and innovation programme under Marie-Sklodowska-Curie n. 892756. A.C. is funded by the European Research Council (ERC) Consolidator Grant ‘vRNP-capture’ 101001634 and the MRC grants MR/R021562/1 and MC_UU_00034/2. J.H. gratefully acknowledges EMBL’s Infection Biology Transversal Theme Synergy Grant and support from the Deutsche Forschungsgemeinschaft (DFG, Grant No.: 267437786, 508497078).

