## Supplemental Information for "TRIM25 exerts broad antiviral activity through diverse, virus-specific modes of RNA recognition"

### Supplementary Information

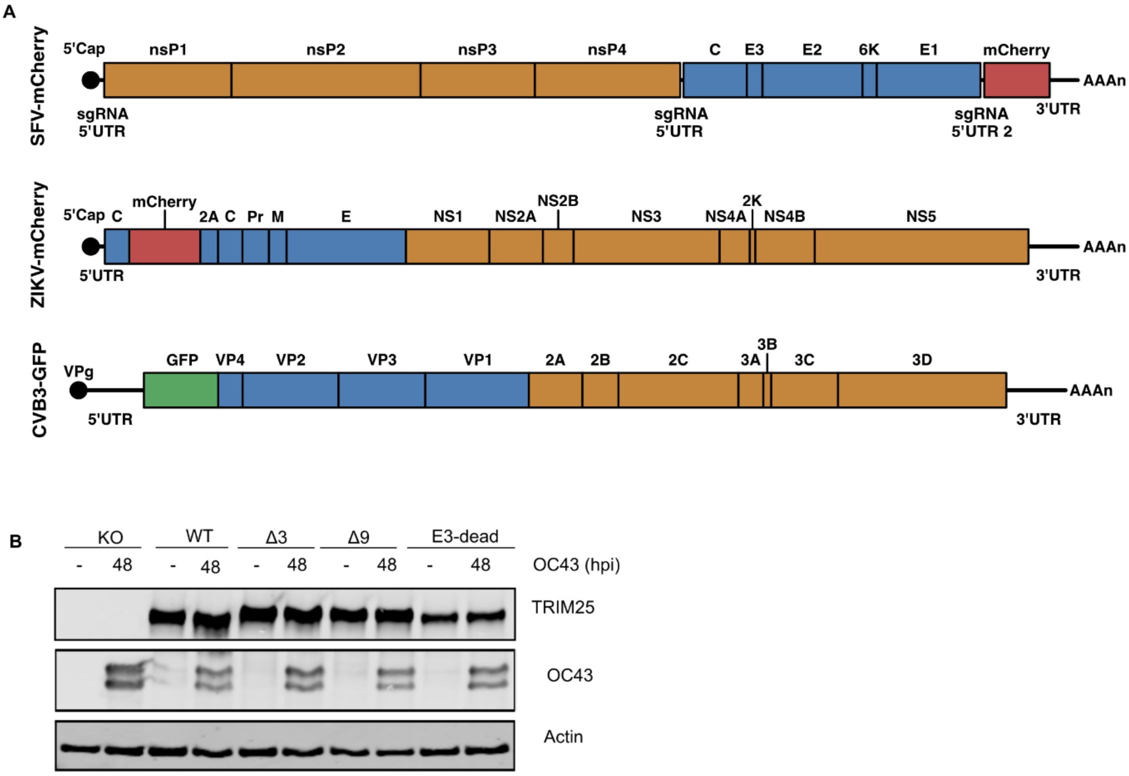


**Supplementary Figure 1.** **(a)** Schematic representation of the genomes of the chimeric constructs of SFV, ZIKV and CVB3 used in this study. **(b)** Western blot analysis of lysates from TRIM25 knockout (KO), wild-type (WT), and mutant cell lines following infection with OC43, showing TRIM25 expression and viral protein levels. Uncropped blots are provided in the source data.

**Supplementary Table 1.** The number of cycles used for the iCLIP2 experiments for each replicate.

| Sample | Threshold cycles (CT) | Number of cycles |
| --- | --- | --- |
| SFV rep1 | 19 | 16 |
| SFV rep2 | 18 | 15 |
| SFV rep3 | 17 | 14 |
| CVB3 rep1 | 23 | 20 |
| CVB3 rep2 | 17 | 14 |

| | | |
|---|---|---|
| CVB3 rep3 | 21 | 18 |
| ZIKV rep1 | 17 | 14 |
| ZIKV rep2 | 16 | 13 |
| ZIKV rep3 | 16 | 13 |
| SMI SFV rep1 | 16 | 14 |
| SMI SFV rep2 | 17 | 13 |
| SMI SFV rep3 | 16 | 13 |
| SMI CVB3 rep1 | 16 | 13 |
| SMI CVB3 rep2 | 16 | 13 |
| SMI CVB3 rep3 | 18 | 15 |
| SMI ZIKV rep1 | 15 | 12 |
| SMI ZIKV rep2 | 14 | 11 |
| SMI ZIKV rep3 | 16 | 13 |

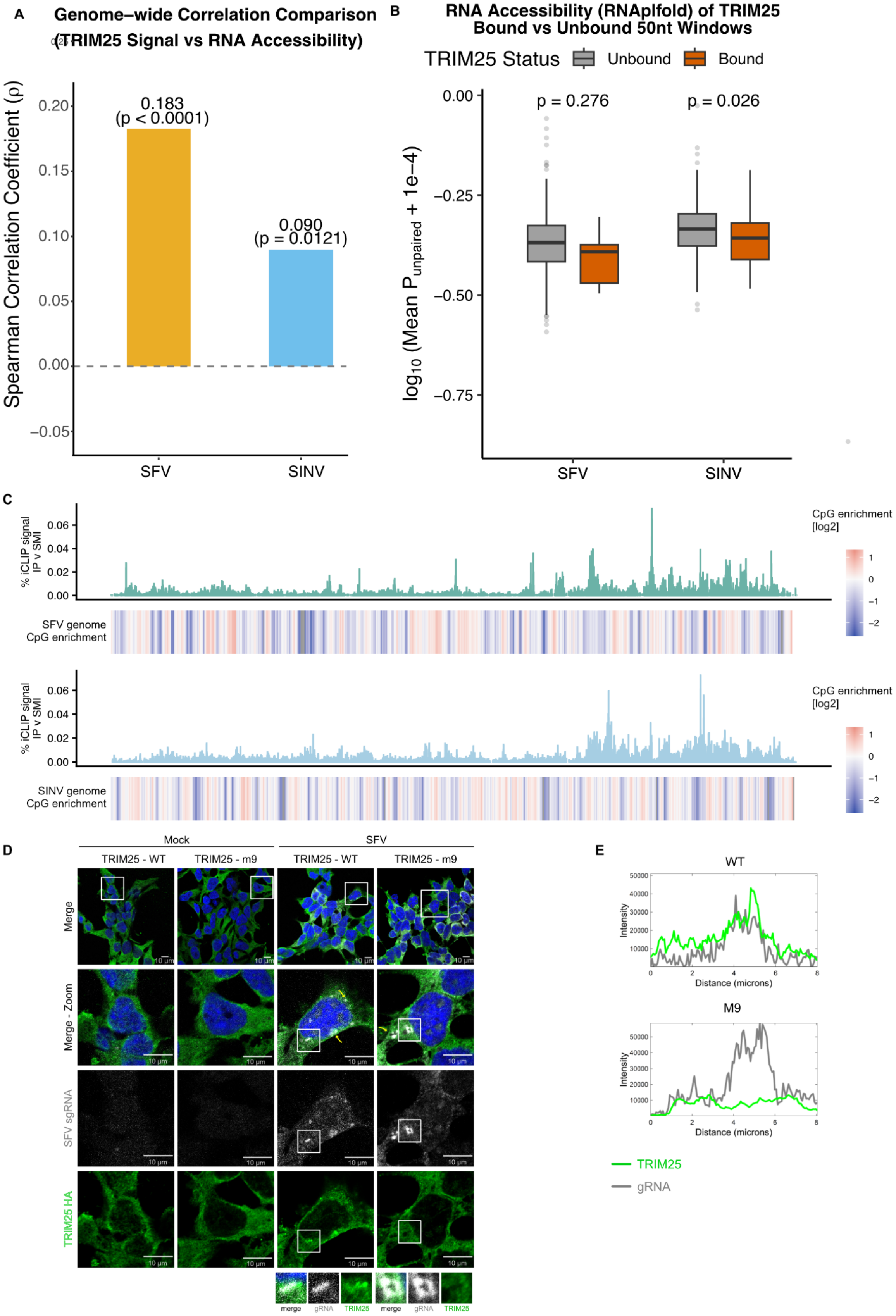


**Supplementary Figure 2. (a)** Genome-wide correlation between TRIM25 iCLIP2 signal and predicted RNA accessibility in ZIKV. RNA accessibility was calculated as the probability of being unpaired (*P*unpaired) using RNAplfold, and TRIM25 binding and accessibility were compared across 50-nt sliding windows using Spearman correlation. **(b)** Comparison of predicted RNA accessibility between high-confidence TRIM25-bound and unbound 50-nt windows. Bound regions were defined from DEWSeq analysis using logFC > 2 and $P < 0.01$. Accessibility is shown as log10(mean *P*unpaired + 1 × 10−4). TRIM25-bound regions showed a tendency towards lower accessibility than unbound regions, but the difference was not significant ($P = 0.652$). **(c)** iCLIP2 signal distribution across the SFV (green) and SINV (blue) genomes and the CpG enrichment maps below each genome. **(d)** Localization analysis by immunofluorescence combined with smFISH in mock- and SFV-infected cells expressing TRIM25-WT or TRIM25-m9. TRIM25 is shown in green, SFV subgenomic RNA (sfRNA) in white, and nuclei in blue. Insets show magnified boxed regions. Scale bars, 10 µm. **(e)** Green and white fluorescence profiles of the regions of interest are displayed TRIM25 (green) and sgRNA (gray) in WT cells and loss of this enrichment in m9 cells.

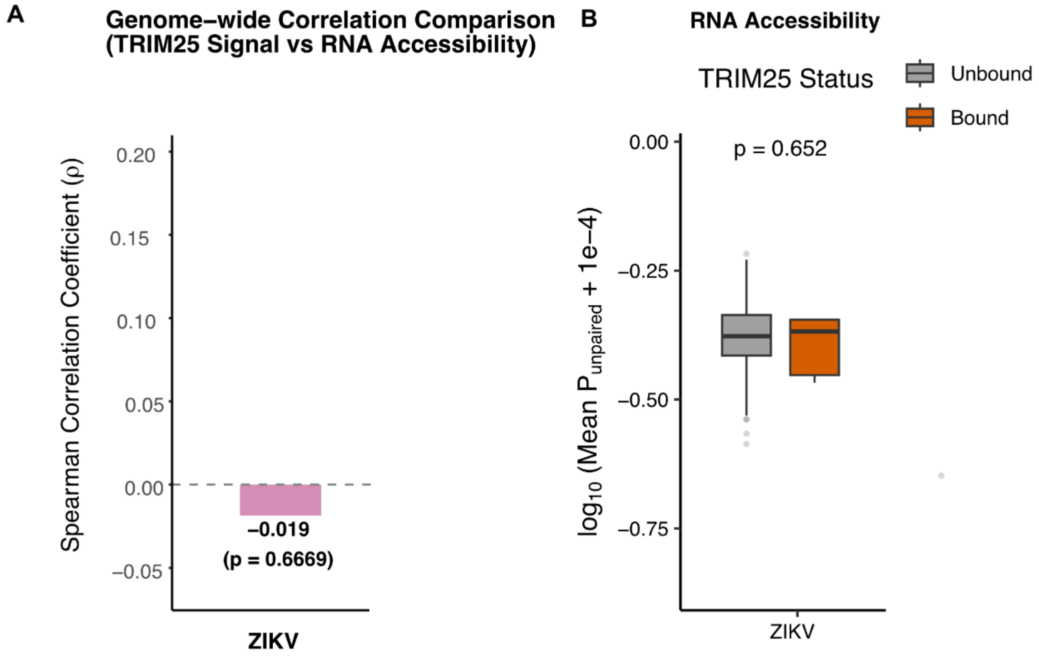


**Figure S3. Relationship between TRIM25 binding and predicted RNA accessibility across the ZIKV genome.**

**(A)** Genome-wide correlation between TRIM25 iCLIP2 signal and predicted RNA accessibility in ZIKV. RNA accessibility was calculated as the probability of being unpaired (*P*unpaired) using RNAplfold, and TRIM25 binding and accessibility were compared across 50-nt sliding windows using Spearman correlation. No significant genome-wide correlation was observed ($\rho = -0.019$, $P = 0.6669$). **(B)** Comparison of predicted RNA accessibility between high-confidence TRIM25-bound and unbound 50-nt windows. Bound regions were defined from DEWSeq analysis using logFC > 2 and $P < 0.01$. Accessibility is shown as log10(mean *P*unpaired + 1 × 10−4). TRIM25-bound regions showed a tendency towards lower accessibility than unbound regions, but the difference was not significant ($P = 0.652$).

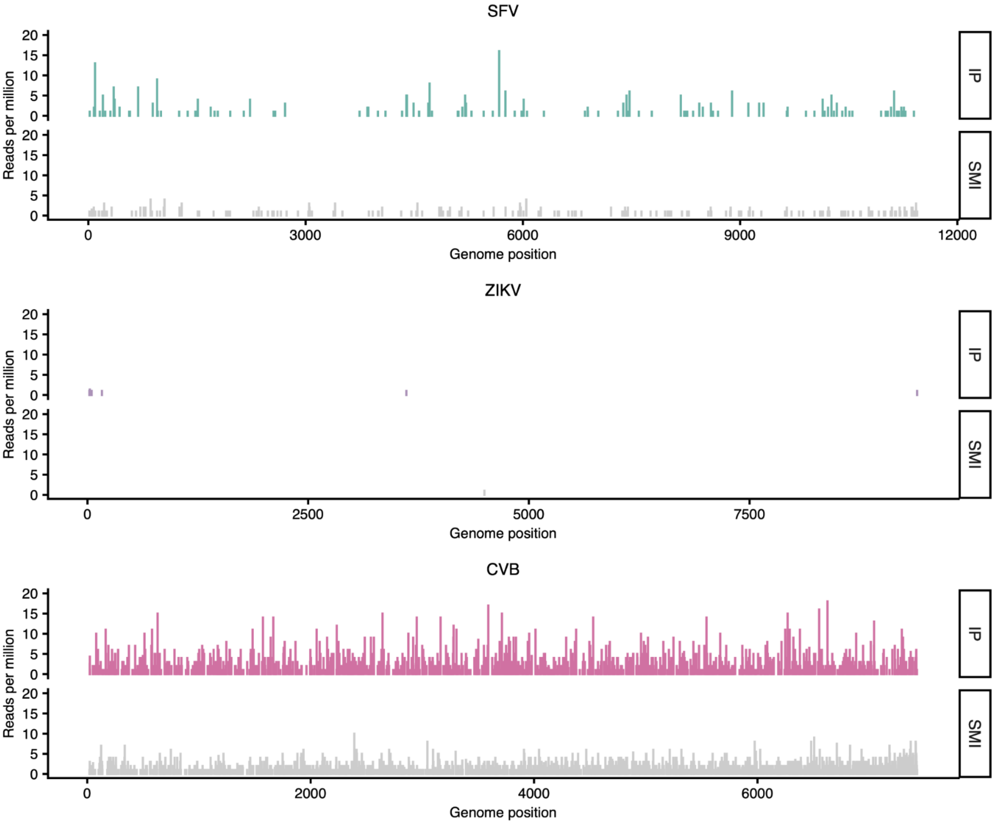


**Supplementary Figure 4.** Metagene-style iCLIP2 profiles showing TRIM25 binding (normalized reads per million, RPM) across the negative strands of alphavirus (SFV and SINV) and flavivirus (ZIKV) genomes. Profiles are aligned to genomic positions, with the SMI region highlighted for reference.
